# Myosin VI regulates IGF-1R trafficking in pancreatic cancer cells

**DOI:** 10.64898/2026.12.04.771489

**Authors:** Duha Vang, Nishaben M. Patel, Ianna S. Debrunner, Edgardo J. Sánchez Rivas, Michael Ritt, Sivaraj Sivaramakrishnan

**Affiliations:** Department of Genetics, Cell Biology and Development, University of Minnesota, Minneapolis, MN, USA; Department of Biochemistry, Molecular Biology, and Biophysics, University of Minnesota, Minneapolis, MN, USA

## Abstract

Type-1 insulin-like growth factor receptor (IGF-1R) is a receptor tyrosine kinase that mediates cell proliferation and survival and is overexpressed in cancers such as pancreatic ductal adenocarcinoma (PDAC). Here, we report a mechanism in which the cytoskeletal motor, myosin VI, drives IGF-1R internalization and phospho-ERK signaling in HEK239 cells. The PDZ-binding motif (PBM) in the IGF-1R C-tail is required to bind the endocytic adaptor protein, GIPC, which engages myosin VI for receptor trafficking. We demonstrate the significance of this pathway in a PDAC cell line, PANC1, where IGF-1R-GIPC interactions and myosin VI activity modulate receptor internalization and translocalization to the Golgi, a feature of migratory cancer cells. Surprisingly, abolishing kinase activity does not impair IGF-1R internalization. Beyond IGF-1R, we demonstrate PDAC-associated cell surface receptor C-tails containing PBMs conformationally regulate myosin VI activity to enhance actin filament gliding speeds. We find that 27% of integral membrane proteins associated with PDAC contain PBMs, expanding the cancer context of this myosin VI-mediated pathway.

## Introduction

The type-1 insulin-like growth factor receptor (IGF-1R) is a ubiquitously expressed transmembrane receptor tyrosine kinase (RTK) that plays an important role in regulating cellular growth and development of various tissue types (Baker et al., 1993; Liu et al., 1993). IGF-1R activation through ligand binding (IGF-1 and IGF-2) triggers downstream signaling cascades involved in cell proliferation, survival, and apoptosis protection (LeRoith et al., 2021). Aberrant IGF-1R signaling is linked to tumorigenesis and metastasis, making it a promising target for cancer therapy (Pollak et al., 2004; Osher & Macaulay, 2019). However, many preclinical interventions, including anti-IGF-1R monoclonal antibodies and tyrosine kinase inhibitors, have failed to demonstrate efficacy over established chemotherapeutic interventions (Guven et al., 2025; Yuan et al., 2018). The limitations of these approaches highlight the need to better understand IGF-1R signaling pathways in cancer. Here, we focus on the role of the intracellular C-terminus in regulating IGF-1R signal transduction.

One of the limitations of targeting IGF signaling is the structural similarity (∼60%) of its two homologous receptors IGF-1R and the insulin receptor (InsR) (LeRoith et al., 1995). Blocking InsR through antibodies that target either IGF-1R or the conserved receptor ectodomain raises concerns for hyperglycemia (Abou-Alfa et al., 2014; Groot et al., 2020; Gualberto & Pollak, 2009). In contrast, the two receptors have divergent intracellular C-termini (C-tail), with a prominent PDZ binding motif (PBM) in IGF-1R (Ligensa et al., 2001). Notably, IGF-1R has been reported to bind several scaffolding and adaptor proteins through its C-tail (Girnita et al., 2005; Kiely et al., 2002; Ligensa et al., 2001). Truncation of the IGF-1R C-tail blocks cell transformation, assessed by colony formation in soft agar (Surmacz et al., 1995). Despite these findings, the regulatory functions of the C-tail are poorly understood. In this study, we examine the role of the IGF-1R C-tail in subcellular trafficking and spatiotemporal signaling.

Emerging evidence indicates that IGF-1-mediated IGF-1R endocytosis and subcellular localization may enhance receptor signaling and contribute to its tumorigenic activities (Aleksic et al., 2010; Rieger et al., 2020; Soni et al., 2023). The PBM of the IGF-1R C-tail was shown to bind GIPC (Booth et al., 2002; Ligensa et al., 2001). Both IGF-1R and GIPC are overexpressed in numerous malignancies (Ahmed et al., 2021; Alfaro-Arnedo et al., 2022; Alkhayyal et al., 2020; Kim et al., 2015), including pancreatic ductal adenocarcinoma (PDAC), where their interactions have been reported to be important for PDAC progression (Hakam et al., 2003; Muders et al., 2006, 2009; Subramani et al., 2014). Further, cell adhesion-dependent autophosphorylation of two tyrosine residues (Y1250, Y1251) in the IGF-1R C-tail promotes receptor internalization and localization at the Golgi apparatus, where it correlates with a migratory cancer phenotype (McDermott et al., 2025; Rieger et al., 2020). While phosphorylation at Y1250/1251 is a hallmark of a Golgi-steered receptor in migrating cancer cells, the mechanisms and cytoskeletal proteins involved in directing trafficking to subcellular compartments such as the Golgi remain unclear.

Myosin VI is an unconventional cytoskeletal motor with minus-end directed movement along actin tracks and has established functions in endocytosis, cell surface receptor transport, and cell migration (Buss et al., 2004; Lanahan et al., 2010; Yano et al., 2006). We have recently shown that myosin VI is involved in the trafficking and shaping of GPCR spatiotemporal signaling profiles through the endocytic adaptor protein, GAIP interacting protein C-terminus (GIPC) (Patel et al., 2024). GIPC is a binding partner of myosin VI that regulates its activity and recruitment to transmembrane receptors for internalization and endosomal transport (Naccache et al., 2006; Rai et al., 2022). Like GIPC, myosin VI is overexpressed in a range of cancers and promotes malignant cell migration and proliferation (Wang et al., 2016; Wang et al., 2016; Yoshida et al., 2004; Yu et al., 2015). The intersection between IGF-1R signaling and myosin VI has not been explored and forms the focus of this study.

Here, we find that myosin VI is involved in IGF-1R internalization and phospho-ERK signaling in HEK293 cells. Mutation of the PBM in the IGF-1R C-tail reveals that GIPC binding is important for receptor trafficking and serves as the direct link between myosin VI and IGF-1R. Our findings extend to endogenously expressed IGF-1R in PANC1, a PDAC cell line. We demonstrate that IGF-1R is trafficked to the Golgi through a myosin VI-dependent pathway. Surprisingly, we find that kinase activity is not necessary for IGF-1R internalization. Suppressing kinase activity through mutagenesis of autophosphorylation sites or with a kinase inhibitor did not block IGF-1R internalization. In contrast, decoupling of the IGF-1R-GIPC binding interface in PANC1 cells using cell penetrating peptides abolishes receptor internalization, highlighting GIPC as a necessary player for this pathway. Mechanistically, the IGF-1R C-tail triggers a conformational change in GIPC, which in turn releases myosin VI autoinhibition with consequent enhanced acto-myosin VI gliding speeds. We find that PBMs are highly prevalent in PDAC-associated proteins with both Class I and III motifs capable of myosin activation through GIPC.

## Results

### IGF-1R internalization and phospho-ERK signaling require myosin VI activity and GIPC engagement

The IGF-1R C-terminal tail has been demonstrated to regulate receptor internalization and activity (Kelly et al., 2012; O’Connor et al., 1997; Rieger et al., 2020). The endocytic adaptor protein, GIPC, was shown to interact with the cytoplasmic tail of IGF-1R (Booth et al., 2002; Ligensa et al., 2001). As a binding partner of myosin VI, GIPC is known to recruit and modulate myosin VI activity (Naccache et al., 2006; Rai et al., 2022). Myosin VI is the only actin-based motor that performs retrograde movement along actin tracks, giving it the ability to be involved in endocytosis and membrane trafficking (Tumbarello et al., 2013; Wells et al., 1999). Despite these observations, the direct connection between myosin VI and IGF-1R has never been explored. Here, we used a selective small molecule inhibitor of myosin VI (TIP) (Heissler et al., 2012) to assess the influence of myosin VI activity on IGF-1R internalization (Fig 1A, B). TIP treatment (100 µM) reduced large puncta formation and focal IGF-1R internalization in IGF-1-stimulated (50 nM) HEK293 cells (Fig 1B, C). Ligand-activated IGF-1R is known to engage the MAPK/ERK/1/2 pathway, which leads to mitogenic signaling and cell proliferation (LeRoith et al., 1995). To evaluate the effect of myosin VI on IGF-1R signaling, we examined phospho-ERK (pERK) 1/2 levels of IGF-1-stimulated (50 nM) HEK293 cells. TIP treatment (10 µM) suppressed the temporal pERK response, with significant differences observed at 15 min and 30 min (Fig 1D). Together, these data suggest that myosin VI is involved in IGF-1-induced IGF-1R internalization and pERK activation.

**Figure 1.**
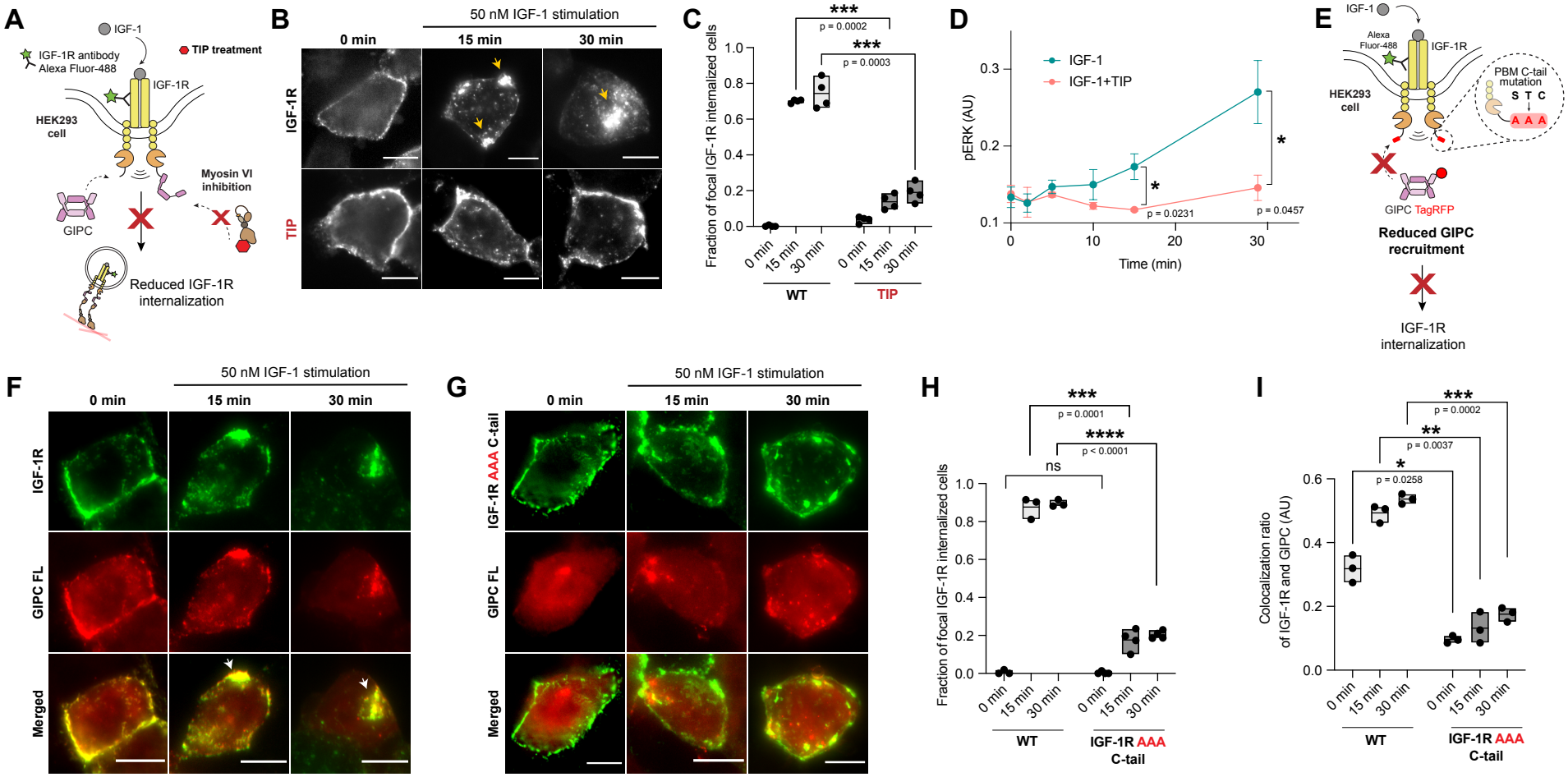
IGF-1R trafficking and pERK signaling is driven by myosin VI and GIPC. **(A)** Schematic of the IGF-1R internalization assay. IGF-1R is labeled with an N-terminal Alexa Fluor-488 primary antibody and stimulated with IGF-1. The C-tail of IGF-1R contains a PDZ-binding motif (PBM) that binds to GIPC, which subsequently engages with myosin VI. TIP binds to the catalytic head of myosin VI, thus inhibiting motor activity. **(B)** Representative images of fixed HEK293 cells expressing IGF-1R, stimulated by IGF-1 (50 nM) with and without TIP treatment (100 µM). Arrows indicate focal IGF-1R internalization. Scale bars are 10 µm. **(C)** Quantification of the fraction of cells containing focal IGF-1R internalization in untreated and TIP treated conditions. Box plot represents the mean +/- SD of four biological replicates (N > 83 cells analyzed per condition for each independent experiment). Statistical significance evaluated by two-way ANOVA, followed by Šídák’s multiple comparisons test. **(D)** pERK signaling in HEK293 cells expressing IGF-1R, stimulated with IGF-1 (50 nM) with and without TIP treatment (10 µM). Data are mean +/- SD of three independent experiments with four-to-five technical repeats per experiment. P-value assessed by paired two-tailed Student’s *t* test. **(E)** Schematic of the IGF-1R internalization assay and GIPC colocalization in HEK293 cells. The PBM of the IGF-1R C-tail is mutated to AAA to prevent GIPC engagement. Cells are co-transfected with GIPC-TagRFP along with the dark WT IGF-1R or the IGF-1R AAA C-tail mutant, which are labeled with a primary IGF-1R Alexa Fluor-488 antibody. **(F)** Representative images of fixed HEK293 cells co-expressing WT IGF-1R (green) and GIPC (red) after IGF-1 (50 nM) stimulation. Arrows indicate focal IGF-1R internalization and co-localization with GIPC. **(G)** Representative images of fixed HEK293 cells co-expressing the IGF-1R AAA C-tail mutant (green) and GIPC (red) upon IGF-1 stimulation. **(H)** Fraction of cells with focal IGF-1R internalization in WT versus AAA C-tail mutant cells. Data represent mean +/- SD across three-to-four biological replicates (N > 43 cells analyzed per condition for each experimental repeat). Fraction values are quantified by dividing the number of cells with focal IGF-1R internalization over the sum of the cells with no IGF-1R internalization and no focal IGF-1R internalization. Statistical significance assessed by two-way ANOVA followed by Šídák’s multiple comparisons test. **(I)** Colocalization ratio between GIPC and IGF-1R with and without the AAA C-tail mutation after IGF-1 stimulation. (N = 15 cells analyzed per condition across three biological replicates). Two-way ANOVA with Šídák’s multiple comparisons test was used to analyze statistical significance.

GIPC is involved in endocytosis and endosomal trafficking and signaling of various transmembrane receptors through its PDZ domain (Katoh, 2013). The IGF-1R C-tail contains a Class III PDZ-binding motif (PBM) (serine-threonine-cysteine) (Harris & Lim, 2001) that promotes GIPC interaction (Booth et al., 2002; Ligensa et al., 2001). To determine whether IGF-1R internalization is mediated by GIPC, we evaluated IGF-1R and GIPC colocalization during receptor internalization in HEK293 cells (Fig 1F, H, I). IGF-1R co-expressed with GIPC-TagRFP showed significant focal IGF-1R internalization (Fig 1F, H) and colocalization (Fig 1G, I) after IGF-1 stimulation (50 nM). We next examined the importance of the IGF-1R C-tail for GIPC recruitment and receptor internalization. The PBM in the IGF-1R C-tail (-STC) was mutated to alanine residues (-AAA), and IGF-1R internalization was assessed in HEK293 cells (Fig 1E, G, H). STC-AAA mutation in the IGF-1R C-tail significantly diminished focal IGF-1R internalization (Fig 1G, H) as well as reduced GIPC interaction and colocalization (Fig 1G, I). These findings support a role for GIPC in IGF1R internalization through engagement with the PBM in the receptor C-tail.

### Myosin VI promotes IGF-1R internalization in pancreatic cancer cells

IGF-1R (Du et al., 2020; Trajkovic-Arsic et al., 2013) and GIPC (Muders et al., 2006, 2009) have been individually implicated in PDAC, an aggressive cancer with a low 5-year survival rate of 13.3% (National Cancer Institute). Activated IGF-1R in cancer cells have been shown to translocalize to the Golgi apparatus (Rieger et al., 2020), which is a proposed feature of the highly migratory phenotype. Myosin VI knockdown in high-grade ovarian carcinoma cells and prostate cancer cells was reported to impair cell spreading and migration (Dunn et al., 2006; Yoshida et al., 2004). To examine a link between myosin VI and IGF1R trafficking, we explored endogenous IGF-1R localization in PANC1 cells. Consistent with their enhanced migratory phenotype (Park et al., 2020), we observed IGF-1R internalization and localization at the Golgi in PANC1 cells after IGF-1 stimulation (Fig 2B). Myosin VI blockade using TIP reduced overall IGF-1R internalization and Golgi localization (Fig 2C, D). Our data suggest IGF-1R endocytosis and intracellular trafficking to the Golgi in a migratory cancer cell line depends on myosin VI activity.

**Figure 2.**
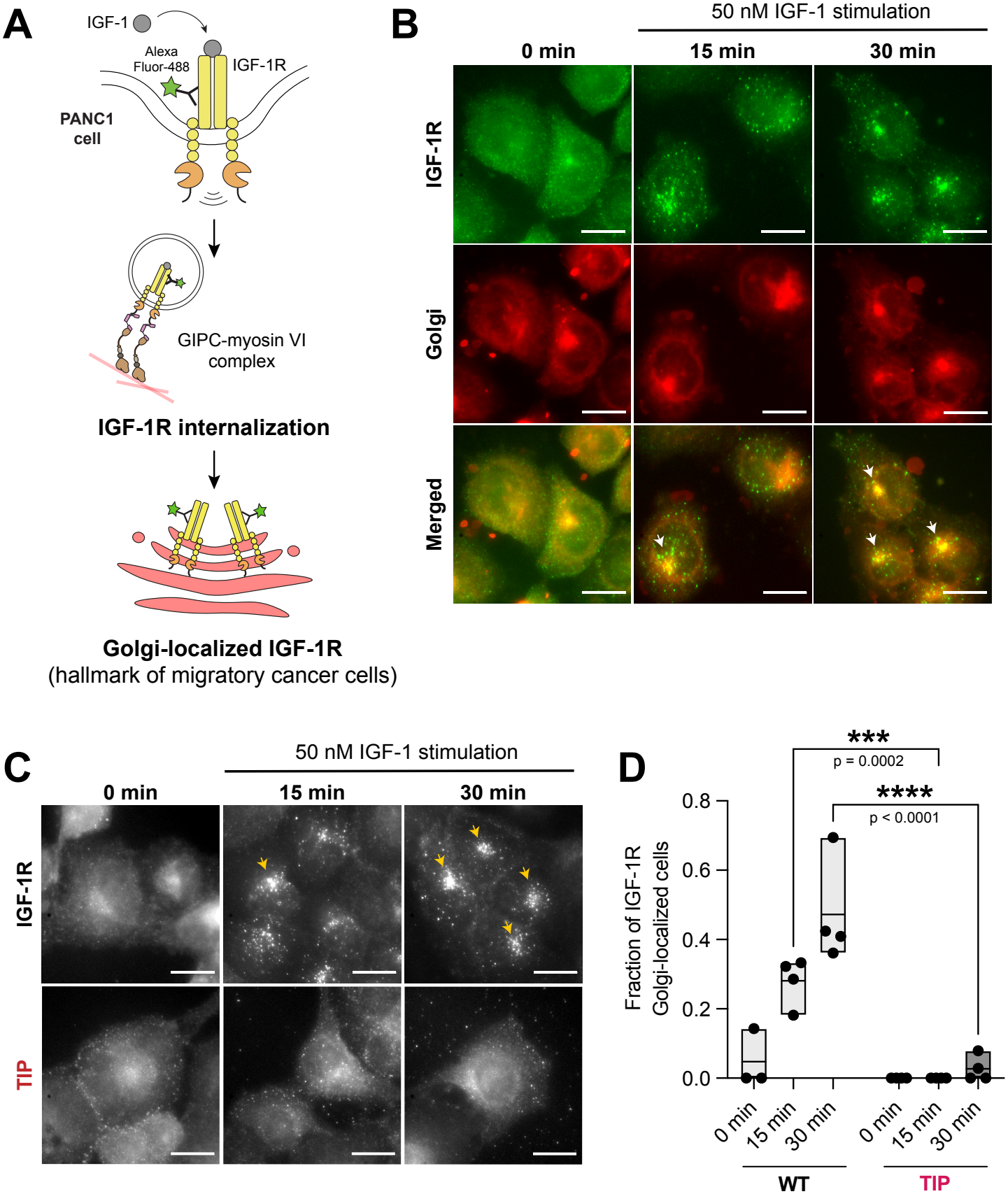
Myosin VI activity is necessary for IGF-1R internalization in PANC1 cells. **(A)** Schematic showing IGF-1R internalization and trafficking to the Golgi apparatus in PANC1 cells. **(B)** Representative images of fixed PANC1 cells after IGF-1 (50 nM) stimulation. Endogenous IGF-1R is labeled with a primary Alexa-Fluor 488 antibody (green) and the Golgi apparatus with a red fluorescent BODIPY TR ceramide complexed to BSA. Arrows indicate Golgi-localized IGF-1R internalization. Scale bars are 20 µm**. (C)** Representative pictures of endogenously labeled IGF-1R in fixed PANC1 cells after IGF-1 stimulation with and without TIP treatment (100 µM). Scale bars are 20 µm. **(D)** Quantification of the fraction of PANC1 cells with IGF-1R localized at the Golgi in WT and TIP treated conditions. Fraction values are derived from dividing the number of cells with Golgi-localized IGF-1R internalization over the sum of the cells with no IGF-1R internalization, cells with non-localized IGF-1R internalization, and Golgi-localized IGF-1R internalization. Each dot represents the mean +/- SD of three-to-four biological replicates (N > 20 cells analyzed per condition for each independent experiment). Statistical differences evaluated by two-way ANOVA with Šídák’s multiple comparisons test.

### Kinase activity does not influence IGF-1R internalization

RTK function in cells is synonymous with its kinase activity. IGF-1 binding to the extracellular domain of IGF-1R results in homodimerization and transautophosphorylation of priming residues in the kinase domain (Favelyukis et al., 2001; Kato et al., 1994). Kinase activity is classically inhibited by ATP-site competitive inhibitors that block ATP binding and kinase priming (Bhullar et al., 2018). To test for a role of kinase activity in IGF-1R internalization and Golgi localization, IGF-1-stimulated PANC1 cells were treated with an established kinase inhibitor BMS-754807 (Carboni et al., 2009; Wittman et al., 2009) (IC50 = 1.8 nM; Fig 3A), which had a marginal effect on IGF-1R internalization and translocalization to the Golgi (Fig 3B, C). However, dual treatment of BMS-754807 (1 µM) and the TIP myosin VI inhibitor (100 µM) impaired IGF-1R trafficking and localization at the Golgi with noticeable significance at 30 min (Fig 3B, C). ATP-site kinase inhibitors are known for their promiscuous inhibition of unrelated kinases (Shah et al., 2013), especially at the higher concentration used (1 µM). To address the role of off-target effects in IGF-1R internalization, we use a previously reported kinase-dead mutant (Y1161F, Y1165F, and Y1166F) (Gronborg et al., 1993; Kato et al., 1994) to examine IGF-1-induced IGF-1R internalization in HEK293 cells (Fig 3D). Focal IGF-1R internalization was observed in cells expressing the IGF-1R FFF kinase-dead mutant (Fig 3E, F). However, this event was blocked by myosin VI inhibition using TIP treatment (Fig 3E, F). Together, our data demonstrate that IGF-1R internalization is independent of its kinase activity and relies on myosin VI for endocytic trafficking.

**Figure 3.**
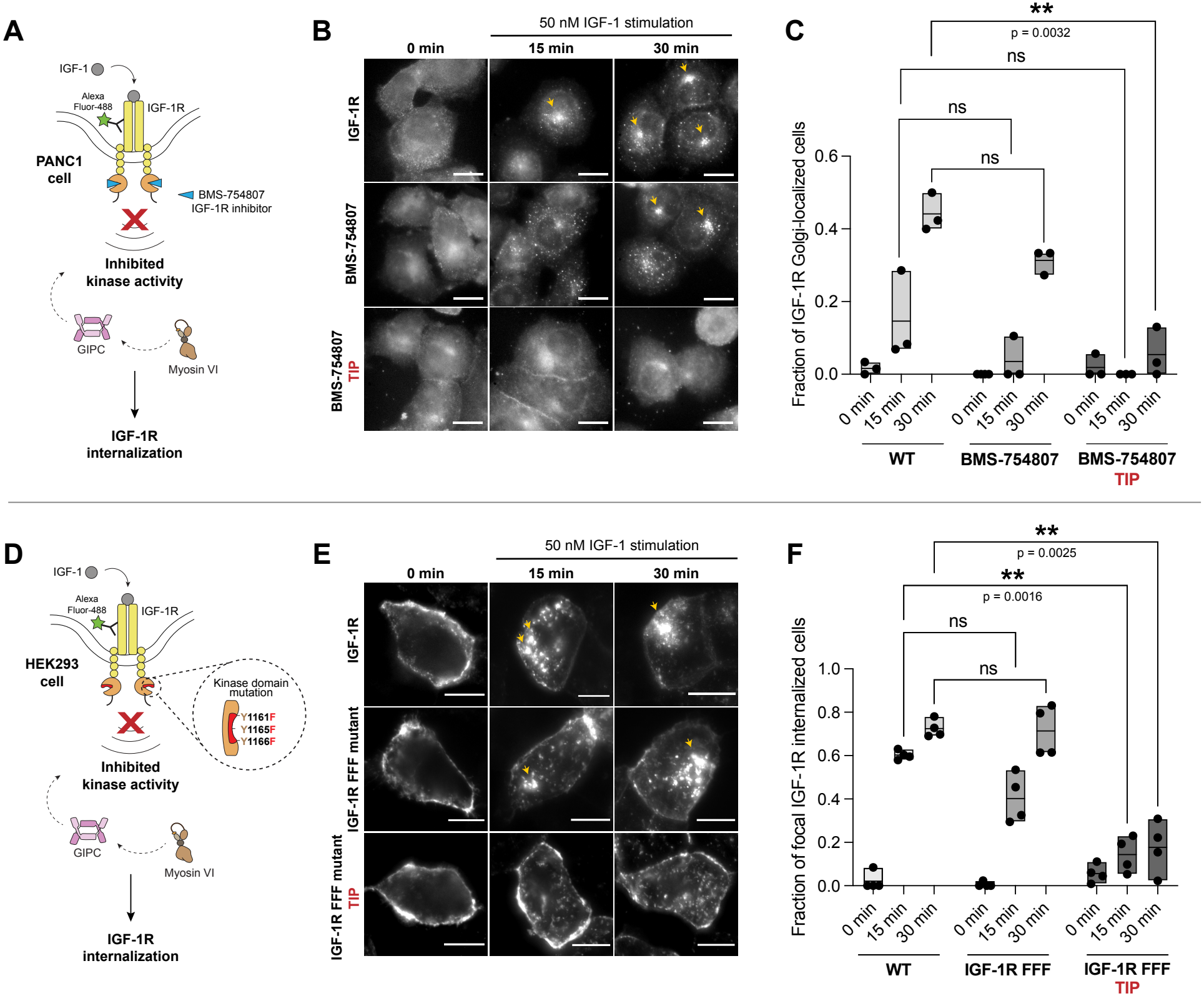
IGF-1R trafficking is independent of its kinase activity. **(A)** Schematic of IGF-1R inhibition by a small molecule kinase inhibitor, BMS-754807, in the receptor internalization assay in PANC1 cells. **(B)** Representative images of fixed PANC1 cells endogenously expressing IGF-1R, which are labeled a primary Alexa-Fluor 488 antibody. Cells are stimulated with IGF-1 (50 nM) and treated with BMS-754807 (1 µM) and a combination of BMS-754807 (1 µM) with TIP (100 µM). Arrows point to internalized IGF-1R localized at the Golgi. Scale bars are 20 µm. **(C)** Quantification of the fraction of cells with Golgi-localized IGF-1R in untreated and treated conditions. Each point represents the mean +/- SD of three biological repeats (N > 20 cells analyzed per independent experiment). Statistical differences were evaluated by two-way ANOVA with Dunnett’s test. **(D)** Schematic of IGF-1R kinase inhibition in the receptor internalization assay in HEK293 cells. Tyrosine residues 1161, 1165, and 1166 in the IGF-1R kinase activation loop are mutated to phenylalanine to prevent autophosphorylation and kinase activity. **(E)** Representative images of fixed HEK293 cells expressing the WT IGF-1R and the IGF-1R FFF kinase dead mutant with and without TIP treatment (100 µM). Scale bars are 10 µm. **(F)** Box plots show the mean +/- SD of the fraction of HEK293 cells with focal IGF-1R internalization in WT IGF-1R and IGF-1R FFF kinase mutant conditions with and without TIP treatment. Four biological replicates were collected (N > 43 cells analyzed per experimental condition). Statistical analysis was computed with two-way ANOVA with Dunnett’s test.

### IGF-1R PBM and GIPC PDZ domain engagement is critical for IGF-1R internalization in pancreatic cancer cells

IGF-1R and GIPC association have been shown to be important for PDAC cell growth (Muders et al., 2006, 2009). To probe for a link between GIPC and IGF-1R internalization in PANC1 cells, we used two synthetic cell penetrating peptides (N-terminal cTAT sequence) (Patel et al., 2019) that are designed to outcompete the interaction between the PBM on IGF-1R and PDZ domain of GIPC in PANC1 cells (Fig 4A, Fig S2C). These peptides include the last 25 amino acids of the native IGF-1R C-tail containing the PBM and an optimized PBM hexapeptide (KKETAV) (Saro et al., 2007). Treatment of the IGF-1R C-tail and KKETAV cell penetrating peptides (50 µM) noticeably disrupted IGF-1R internalization and Golgi localization in PANC1 cells after IGF-1 stimulation for 30 min (Fig 4B, C). These findings establish the importance of IGF-1R PBM and GIPC PDZ domain interactions in mediating IGF-1R trafficking and localization at the Golgi in pancreatic cancer cells.

**Figure 4.**
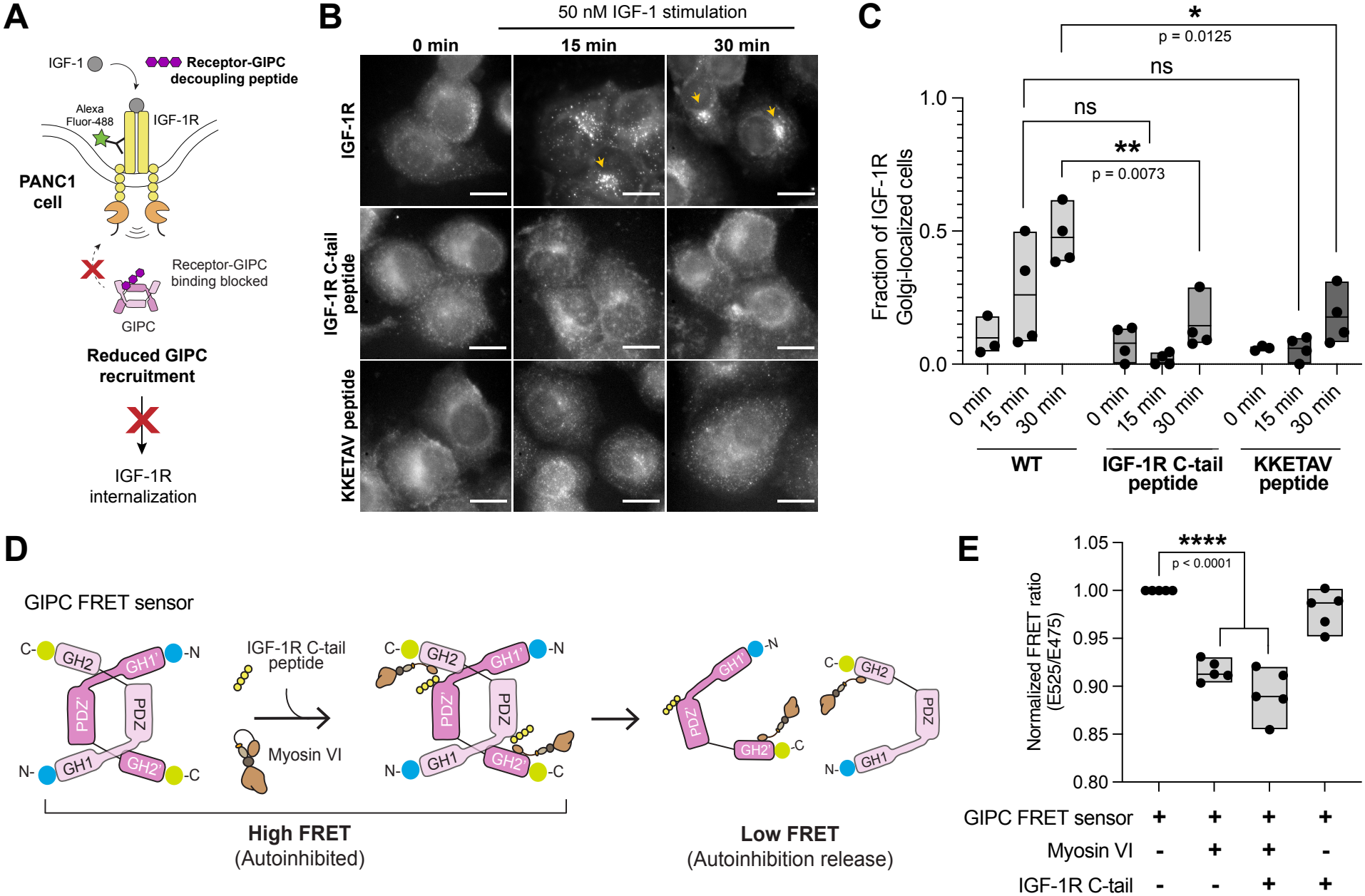
IGF-1R and GIPC interactions are required for receptor internalization in PANC1 cells. **(A)** Schematic illustration of inhibiting IGF-1R internalization by two selected cell-penetrating decoupling peptides in PANC1 cells. The IGF-1R C-tail peptide contains the last 25 amino acids of its C-tail. The KKETAV peptide contains a KKETAV sequence, which is a known PDZ domain binding hexapeptide. Both peptides possess an N-terminal cTAT sequence for cell permeability. **(B)** Representative images of fixed PANC1 cells endogenously expressing IGF-1R and labeled a primary Alexa-Fluor 488 antibody. Cells are stimulated with IGF-1 (50 nM) and treated with 50 µM of the cell-penetrating IGF-1R C-tail or KKETAV peptides. Arrows point to internalized IGF-1R localized at the Golgi. Scale bars are 20 µm. **(C)** Quantification of the fraction of cells with Golgi-localized IGF-1R in the WT and cell-penetrating peptide treated conditions. Data show the mean +/- SD of three biological replicates (N > 18 cells analyzed per condition for each independent experiment). Statistical differences were evaluated by two-way ANOVA with Dunnett’s test. **(D)** Schematic of the intramolecular FRET sensor assay for measuring conformational changes in GIPC. In its resting state, GIPC forms a homodimer through a domain-swapped, autoinhibitory conformation (high FRET), which is released upon receptor C-tail and myosin VI binding (low FRET). **(E**) Calculated FRET ratio for the GIPC intramolecular FRET sensor (50 nM) with the IGF-1R C-tail peptide (100 µM) and myosin VI (1 µM). Mean +/- SD of four biological replicates are represented. Statistical analysis was computed with two-way ANOVA, followed by Dunnett’s test.

GIPC exists as a domain-swapped autoinhibited dimer, where the PDZ domain of one monomer is mutually inhibited by the myosin VI binding domain (GH2 domain) of the other (Shang et al., 2017). Previous studies have shown that the Plexin D1 receptor PBM binding to the PDZ domain of one GIPC homodimer partially releases its autoinhibition, which facilitates its subsequent interaction with myosin VI (Shang et al., 2017). To test for this mechanism with the IGF-1R PBM, we created a GIPC intramolecular FRET sensor to evaluate its interaction with an IGF-1R C-tail peptide and myosin VI (Fig 4D, Fig 5B). The FRET ratio reports the degree of autoinhibited homodimer species in the GIPC sensor. The IGF-1R C-tail peptide (100 µM) minimally reduced FRET of the GIPC sensor (50 nM), whereas the addition of myosin VI (1 µM) significantly diminished GIPC autoinhibition (Fig 4E). Myosin VI alone or in combination with IGF-1R C-tail had similar effects on GIPC autoinhibition (Fig. 4E). Overall, this data suggests that the autoinhibitory release of GIPC is modulated primarily by myosin VI.

**Figure 5.**
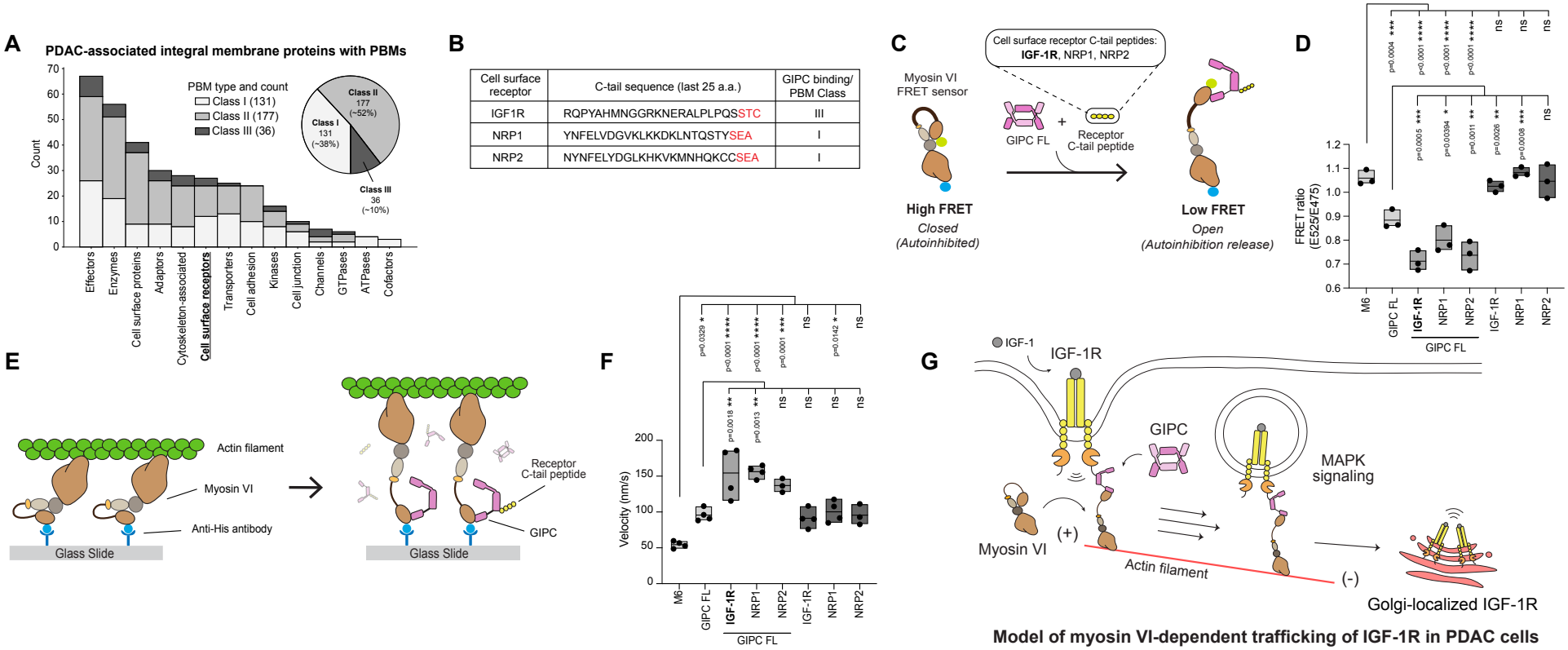
GIPC and PDAC cell surface receptor C-tail peptides modulate myosin VI activity. **(A)** PDAC-associated integral membrane proteins retrieved from the Human Protein Atlas database. Out of 1,274 proteins identified (Fig S2E), 344 proteins were found to possess a PBM in the last three amino acids of their sequences. These PBM-containing proteins were categorized into Class I (S/T-X-Φ), II (Φ-X-Φ), or III (X-X-C) PBM type, and further sorted into specific protein groups based on their function (Table S1). **(B)** Table displaying the C-tail sequences of cell surface receptors associated with PDAC. IGF-1R C-tail contains a Class III PBM, while NRP1 and NRP2 C-tails have a Class I PBM. **(C)** Schematic illustration of the myosin VI conformational FRET assay in the presence of GIPC and cell surface receptor C-tail peptides. The myosin VI intramolecular FRET sensor, when inactive, forms an autoinhibited confirmation with its catalytic head folded on its cargo-binding tail (low FRET). Release of this autoinhibition through GIPC and receptor C-tail binding is needed to activate the motor (high FRET). **(D)** FRET ratio quantification of the myosin VI intramolecular sensor in the presence of GIPC (2 µM) and cell surface receptor C-tail peptides (100 µM). Mean +/- SD of three to four biological repeats are represented and statistically analyzed by two-way ANOVA with Tukey’s test. **(E)** Schematic representation of the surface actin filament gliding assay performed to evaluate the motility of myosin VI. **(F)** Myosin VI motility velocities with GIPC (2 µM) and cell surface receptor C-tail peptides (100 µM). Mean +/- SD of three-to-four biological repeats were collected and statistically assessed by two-way ANOVA with Tukey’s test. **(G)** Our proposed model for myosin VI-dependent trafficking of IGF-1R, wherein the PBM in the receptor C-tail recruits a GIPC-myosin VI complex, transporting the receptor to the Golgi in cancer cells.

### Myosin VI activity is facilitated by GIPC-PBM interactions of PDAC integral membrane receptors

IGF-1R is one of many cell surface receptors that are associated with PDAC. Specifically, examination of the Human Protein Atlas database reveals 167 putative Class I (S/T-X-Φ) and III (X-X-C) PBM sequences (Harris & Lim, 2001) that together comprise ∼13% of proteins implicated in PDAC (Fig 5A, Fig S2E, Table S1). Further, inclusion of Class II PBMs (Φ-X-Φ) (Harris & Lim, 2001) that captures a broader range of sequences suggests ∼27% of PDAC associated proteins have putative PBMs (Fig 5A, Fig S2E, Table S1). To address the role of these distinct motifs on myosin VI activity, we examined the impact of two Class I and one Class III PBMs on myosin VI conformation (Fig 5B, C). Specifically, IGF-1R has a prototypical PDZ Class III PBM (-STC) (Fig 5B). Neuropilin 1 and 2 (NRP1/2), which are co-receptors to vascular endothelial growth factor receptors and are overexpressed in PDAC (Borchardt et al., 2019; Fukahi et al., 2004), have a classical type I PBM (-SEA) (Fig 5B). We have previously shown that truncated GIPC containing the myosin interacting region (MIR) releases myosin VI autoinhibition (Rai et al., 2022). We find that the full length (FL) GIPC (2 µM) elicited a modest decrease in FRET for the myosin VI sensor (50 nM), consistent with a release of autoinhibition (Fig 5C, D). However, the addition of the PBM C-tail peptides (100 µM) had a substantial augmented effect (Fig 5D). To understand the impact of these conformational changes on myosin VI activity, we used these PBM C-tail peptides in an *in vitro* surface motility assay (Fig 5E, F). Consistent with their effect on myosin VI conformation, GIPC mildly enhanced actin gliding speeds (Fig 5F), whereas the addition of the PBM C-tail peptides enhanced myosin VI motility by a three-fold increase (Fig 5F). Together, these data demonstrate that GIPC interaction with PBMs of cell surface receptor C-tails associated with PDAC, including IGF-1R, can regulate myosin VI autoinhibitory release and subsequent activity.

## Discussion

Our study dissects a myosin VI-dependent mechanism for regulating spatiotemporal localization and signaling of IGF-1R. We propose a model wherein IGF-1-induced IGF-1R internalization occurs through GIPC binding to the receptor C-tail via its PBM sequence, which in turn recruits myosin VI for receptor trafficking (Fig 5G). IGF-1R C-tail and GIPC interactions release myosin VI autoinhibition and increase acto-myosin VI gliding speeds, consistent with enhanced internalization and intracellular transport of IGF-1R containing vesicles in cells. Myosin VI activity is necessary for IGF-1R translocalization to Golgi compartments in pancreatic cancer cells. Further, myosin VI activity is essential for IGF-1 stimulated ERK1/2 phosphorylation and MAPK activation, a prominently dysregulated signaling pathway in cancers. The PBMs of proangiogenic co-receptors that are overexpressed in PDAC also activate myosin VI through GIPC, suggesting a broader mechanism of subcellular receptor trafficking in pancreatic cancer cells.

While previous studies have demonstrated a GIPC-IGF-1R interaction through the receptor C-tail, they report conflicting effects on cell proliferation and migration (Choi et al., 2010). GIPC was associated with cell proliferation in pancreatic cancer cells (Muders et al., 2006), whereas its overexpression attenuated cell migration in a breast cancer cell line (Booth et al., 2002). Our data demonstrate that the GIPC-IGF-1R complex activates myosin VI, leading to receptor internalization and trafficking to the Golgi in PANC1 cells. We find that blocking myosin VI activity or decoupling IGF-1R from GIPC using cell permeable peptides abolishes Golgi-localized IGF-1R in PANC1 cells (Fig 2, 4). Given the established positive correlation between Golgi-localized receptor and cancer cell migration (Rieger et al., 2020), our study highlights a central role for myosin VI in driving oncogenic signaling through IGF-1R.

Ligand-activation of IGF-1R results in receptor homodimerization and trans-autophosphorylation through the kinase domain. Among the many phosphorylation sites on IGF-1R, adhesion-stimulated phosphorylation of the Y1250/1251 residues in the C-tail are important for receptor internalization and Golgi translocalization (Rieger et al., 2020). However, the IGF-1R C-tail-GIPC interaction is reported to be independent of its kinase activity, when examined during frog oocyte maturation (Booth et al., 2002). Our data corroborate this observation, as surface localized IGF-1R colocalizes with GIPC in the absence of IGF-1 stimulation (Fig 1F). Further, our data extend this finding to demonstrate that myosin VI traffics and localizes IGF-1R to the Golgi, independent of the receptor phosphorylation state. We find that disruption of kinase activity through a kinase dead mutant (Y1161F, Y1165F, Y1166F) does not block IGF-1R internalization (Fig 3D-F). Moreover, an ATP-competitive kinase inhibitor (BMS-754807) does not inhibit Golgi translocalization of IGF-1R (Fig 3A-C). We speculate that Y1250/1251 phosphorylation and PBM-dependent GIPC engagement are parallel mechanisms that drive IGF-1R internalization.

Subcellular compartmentalized RTK signaling may present challenges for receptor-targeted interventions in cancer by potentially evading soluble monoclonal antibody therapies. Several studies report that the Golgi apparatus plays a critical role in oncogenic RTK signaling (Frazier et al., 2019; Obata et al., 2017; Ye et al., 2016). Overexpressed or mutated RTKs accumulate at Golgi endocompartments, where they can remain active and drive persistent downstream signaling. We observe that IGF-1-induced MAPK activation is dependent on myosin VI activity (Fig 1D, Fig S1C), suggesting an endomembrane compartment as the basis for this signaling response. Further, Golgi translocalization is not dependent on kinase activity, suggesting traditional kinase inhibitors may not block subcellular RTK roles that are independent of its enzymatic function. Hence, targeting this internalization pathway could retain cell surface localization of the receptor, thereby increasing the efficacy of IGF-1R directed therapies. We demonstrate proof-of-concept for this strategy by inhibiting myosin VI activity (Fig 2) or using PBM cell-penetrating peptides (Fig 4A-C) derived from an optimized PBM sequence and the IGF-1R C-tail.

Cell surface targets have emerged as an effective class for anticancer therapeutic strategies. We find that about ∼27% of PDAC-associated integral membrane proteins contain PBM sequences (Fig 5A, Fig S2E, Table S1). Of these, Class I and III PBM-containing cell surface receptors, including IGF-1R and NRP1/2, can activate myosin VI through GIPC engagement (Fig 5C). Beyond RTKs, our previous study with GPCRs demonstrated that distinct PBM sequences serve as barcodes to differentially module myosin VI activity (Patel et al., 2024). Hence, the myriad of individual PBM sequences associated with PDAC are likely to contextually regulate receptor function in concert with the elevated levels of GIPC and myosin VI that are a hallmark of several cancers. These observations suggest broader mechanistic implications for myosin VI in PDAC progression that will form the focus of future efforts to enhance targeted cancer therapies.

## Materials and Methods

### Cell culture

HEK293 Flp-In T-Rex cells (HEK293 cells; ThermoFisher, R78007) and PANC1 cells (ATCC, CRL-1469) were cultured in Dublecco’s modified eagle medium (DMEM; Life Technologies). Media were supplemented with 10% fetal bovine serum (FBS; GenClone), 20 mM HEPES (Corning), and GlutaMAX (ThermoFisher). Cells were maintained in a humidified chamber at 37°C with 5% CO_2_ and routinely split at 80-90% confluency every 3 to 4 days in 10 cm culture plates. *Spodoptera frugiperda* insect cells (Sf9 cells; ThermoFisher) were cultured in Sf900-II media (Life Technologies) and supplemented with 1x antibiotic-antimycotic (Life Technologies). Sf9 cells were maintained in a shaking incubator at 28°C and split every 3 to 4 days.

### Plasmid constructs

Human IGF-1R was cloned into a pcDNA/FRT (ThermoFisher) vector using standard cloning techniques. IGF-1R C-tail mutant (-STC to -AAA) and IGF-1R kinase inactive (Y1161F, Y1165F, Y1166F) constructs were created by PCR and cloned into a pcDNA vector. Human GIPC1 (referred to as GIPC) was cloned with a C-terminal TagRFP and FLAG tag into a pcDNA/FRT vector.

Full length human myosin VI, myosin VI intramolecular FRET sensor containing an N-terminal mCerulean and C-terminal mCitrine tags, full length GIPC, and GIPC myosin-interacting region (MIR) were cloned into pBiex1 backbone (Novagen) as previously described (Rai et al., 2022). Standard cloning approaches were used to clone a full length GIPC intramolecular FRET sensor with N-terminal mCerulean and C-terminal mCitrine tags into pBiex1.

### Sf9 protein expression and purification

Proteins used in the FRET and motility assays were expressed and purified in *Spodoptera frugiperda* (Sf9) insect cells as previously described (Rai et al., 2022). Proteins were transiently transfected with Escort IV (MilliporeSigma) in Sf9 cells for 72 hours. Sf9 cells were lysed in ice-cold 3 mL lysis buffer (20 mM imidazole pH 7.5, 200 mM NaCl, 4 mM MgCl2, 0.5 mM EDTA, 1 mM EGTA, 0.5% IGEPAL, 7% sucrose, 5 µg/ml aprotinin, 5 µg/ml leupeptin, 5 µg/ml phenylmethylsulfonyl fluoride (PMSF), 5 mM DTT), then centrifuged at 176,000 g for 25 min at 4°C (TLA 100.4 Beckman). Supernatants were incubated with 75-100 µL anti-FLAG affinity resin (MilliporeSigma) for 1.5 hours at 4°C, then washed three times with 0.5 mL ice-cold wash buffer (20 mM imidazole pH 7.5, 150 mM KCl, 5 mM MgCl2, 1 mM EDTA, 1 mM EGTA, 5 µg/ml aprotinin, 5 µg/ml leupeptin, 5 µg/ml PMSF). Supernatant from the final wash was aspirated off. Finally, 100 µL of cold wash buffer and 0.2 mg/ml FLAG peptide (MilliporeSigma) were added to the resin pellet containing the protein. Protein bound to the resin was eluted overnight in 4°C. The following day, the eluted protein was collected and quantified using BSA standards on a 10% SDS-PAGE gel.

### Intramolecular GIPC conformational FRET assay

Full length myosin VI and GIPC intramolecular FERT sensor proteins were expressed and purified from Sf9 cells. Experiments were performed in assay buffer (20 mM imidazole (pH 7.5), 25 mM KCl, 4 mM MgCl2, 1 mM EGTA, 1 mM DTT) with 0.1 mg/mL BSA. GIPC intramolecular FRET sensor was added at 50 nM, myosin VI at 1 µM, and IGF-1R C-tail peptide (GenScript; Fig 5B for sequence) at 100 µM, respectively. On a Fluoromax-4 spectrofluorometer (HORIBA Scientific), protein samples were excited at 430 nm (mCerulean, 8 nm bandpass). Emission spectra from 450 nm to 650 nm (4 nm bandpass at 1 nm interval) were retrieved. The FRET ratios between mCitrine (525 nm) and mCerulean (475 nm) emission peaks were calculated. Three technical replicates were collected for three biological repeats.

### Intramolecular myosin VI conformational FRET assay

Full length GIPC and myosin VI intramolecular FRET sensor proteins were expressed and purified from Sf9 cells as described above. All experimental conditions were prepared in a reaction mix containing assay buffer (20 mM imidazole (pH 7.5), 25 mM KCl, 4 mM MgCl2, 1 mM EGTA, 1 mM DTT), 0.1 mg/mL BSA, 10 µM calmodulin (MilliporeSigma), 0.5 µM dark F-actin, and 2 mM ATP (EMD Millipore). Myosin VI intramolecular FRET sensor was added at 50 nM, GIPC at 2 µM, and individual receptor C-tail peptides at 100 µM. IGF-1R, NRP1, and NRP2 receptor C-tail peptides were commercially synthesized (GenScript; Fig 5B for C-tail sequences). FRET experiments were measured on a Fluoromax-4 spectrofluorometer (HORIBA Scientific). Protein samples were excited at 430 nm (8 nm bandpass) and the emission spectra from 450 nm to 650 nm (4 nm bandpass at 1 nm interval) were recorded. FRET ratios of the emission peaks for mCitrine (525 nm) and mCerulean (475 nm) were quantified. Three technical repeats were obtained per condition for each biological replicate.

### Surface actin gliding motility assay

All motility assays using myosin VI and GIPC proteins were performed at room temperature and as previously described (Rai et al., 2022). Glass coverslips (22 x 22 mm, Corning) were dipped in a 2% colloidin solution (Electron Microscopy Sciences) in amyl acetate, then air dried in a fume hood. Humidity flow chambers were made by placing the colloidin-coated coverslip onto double-sided tape on a glass slide. In the flow chamber, anti-His antibody (0.02 mg/mL, Qiagen) in assay buffer (AB) (20 mM imidazole (pH 7.5), 25 mM KCl, 4 mM MgCl2, 1 mM EGTA, 1 mM DTT) was added and incubated for 4 minutes. The flow chamber was washed three times with AB, then blocked with AB containing 1 mg/mL BSA (AB.BSA) for 2 minutes. For the myosin VI condition, myosin VI (200 nM) was passed through the chamber and incubated for 4 minutes. For the myosin VI and adaptor condition, myosin VI and GIPC (2 µM) were preincubated for 4 minutes, then passed through the chamber and incubated for 4 minutes. For the receptor C-tail condition, the myosin VI, GIPC, and receptor C-tail peptide (100 µM) were preincubated for 4 minutes and flowed into the chamber for a 4 minute incubation. All unbound protein after this incubation step was washed off using AB.BSA buffer. Then, a motility activation solution was added into the chamber containing AB.BSA buffer, 0.5 µM Alexa-647 phalloidin (Invitrogen) labeled F-actin, 2 mM ATP, 1 mM phosphocreatine (MilliporeSigma), 0.1 mg/mL creatine phosphokinase (MilliporeSigma), 0.6% glucose, 45 µg/mL catalase (MilliporeSigma), 25 µg/mL glucose oxidase (MilliporeSigma). The glass slide with the flow chamber was mounted on the stage of a Nikon Eclipse Ti inverted fluorescence microscope with an Evolve EMCCD camera (Photometrics). The actin gliding motility assay was imaged using a 100x oil immersion objective with 1.4 numerical aperture (NA) at a 1 frame per second rate for 3 minutes. Finally, the myosin VI motility data were analyzed in Fiji using the MTrackJ plugin to track the speed of fluorescently labeled actin filaments. At least 27-30 actin filaments were analyzed per condition across four biological samples.

### Receptor internalization and colocalization assay in HEK293 cells

Autoclaved glass coverslips (22 x 22 mm, Corning) were placed in 35 mm plates (GenClone) and coated with 0.001% poly-L-lysine (MilliporeSigma) in Ultrapure dH_2_O. Coverslips were incubated in a sterile fume hood at room temperature for 15 minutes, then washed three times with 1 mL Ultrapure dH_2_O and air dried. HEK293 cells were seeded on the coated coverslips in each 35 mm plate at 2e5 cells per mL density and maintained at 37°C with 5% CO_2_. After 24 hours, cells were washed with 1 mL room temperature PBS. Cells were simultaneously serum starved with DMEM media only and transfected with polyethylenimine transfection reagent (PEI, 4 µL/mL; PolySciences), Opti-MEM media (100 µL/mL) and pcDNA. For receptor only conditions, cells were transfected with IGF-1R (1 µg/mL) or IGF-1R FFF kinase mutant (1 µg/mL) pcDNA. For co-transfections, cells were transfected with pcDNA of the IGF-1R AAA C-tail mutant (0.7 µg/mL) and GIPC-TagRFP (0.5 µg/mL). After 24 hours post-transfection and serum-starvation, coverslips were gently washed with 1 mL of cold DMEM containing 0.1% BSA (MilliporeSigma) (DMEM assay media) and incubated in 1 mL of DMEM assay media at 4°C for 15 minutes for blocking. Next, a humidity chamber was created by placing a distilled water saturated Chemwipe tissue into a plastic freezer box. Parafilm sheets were then placed on top of the Chemwipe. After BSA blocking, 50 µL of the IGF-1R primary Alexa-Fluor 488 antibody (1:50 dilution; IGF-1 Receptor α/IGF1R Antibody (1H7), Santa Cruz Biotechnology, sc-461) in DMEM assay media was placed on the Parafilm strip for each coverslip. Coverslips with the cell side were then flipped facedown onto the antibody mixture. The box was sealed and the cells are incubated at 4°C for 1 hour for antibody labeling.

For the IGF-1 (Bio-Techne, 291-G1) stimulation with and without myosin VI inhibitor TIP (MilliporeSigma), Protocol A (Figure S1A) was used after the antibody labeling. Coverslips that will be stimulated with IGF-1 only were washed with DMEM, then transferred into new 35 mm plates containing 1 mL room temperature DMEM and incubated for 15 minutes at 37°C. For TIP conditions, coverslips were placed into new 35 mm plates and pretreated with 100 µM TIP in DMEM for 15 minutes at 37°C. Then, coverslips for the 0 minute timepoint (T0) were washed three times with PBS and fixed with 4% paraformaldehyde (PFA; 16% formaldehyde solution, ThermoFisher) in PBS for 10 minutes. For the 15 minute (T15) and 30 minute (T30) time course coverslips, cells were stimulated with IGF-1 (50 nM) or IGF-1 with TIP (100 µM) in DMEM. Cells were incubated at 37°C until the end of the time course, then washed with PBS and fixed as described for T0.

For IGF-1R FFF mutant internalization and GIPC-IGF-1R (WT and AAA mutant) colocalization/IGF-1R internalization, Protocol B (Figure S1B) was performed after IGF-1R antibody labeling. T0 coverslips were washed three times with PBS and fixed with 4% PFA for 10 minutes. T15 and T30 coverslips were stimulated with 50 nM IGF-1 and incubated at 37°C for 15 and 30 minutes, then washed with PBS and fixed.

After PFA fixation, all coverslips were washed three times with PBS followed by three washes with Milli-Q water, then airdried for 15 to 30 minutes with the cell side facing up. Coverslips were mounted onto glass slides using Prolong Anti-Fade Mountant (ThermoFisher) and stored overnight to allow curing. The following day, coverslips were sealed with valap (vaseline/lanolin/paraffin). Images were taken on a Nikon Eclipse Ti inverted epifluorescence microscope using a 100x oil immersion objective with 1.4 NA and an Evolve EMCCD camera (Photometrics) or a PCO.edge sCMOS camera in the Nikon Elements software. 0.6 µm distance Z-plane images were acquired and processed in Fiji by using maximum intensity Z-projection. Images were analyzed by quantifying the fraction of cells with focal IGF-1R internalization (Type B cells). This value was calculated from dividing the number of cells with focal IGF-1R internalization (Type B cells) over the sum of the cells with focal IGF-1R internalization (Type A cells) and no focal IGF-1R internalization (Type B cells). At least 43 cells were analyzed per experimental condition across four biological replicates.

Colocalization quantification for GIPC-TagRFP and IGF-1R (WT and AAA C-tail mutant) was performed in Fiji. Cells expressing both GIPC and IGF-1R were selected and cropped. Images for the IGF-1R and GIPC channels were separated per cell. The background intensity for the IGF-1R channel image was subtracted and the final image was used as the background value. The GIPC channel image was set to threshold as a mask. Both images were multiplied to generate a results image containing the intensity overlap of the two channels. GIPC and IGF-1R colocalization value was calculated as the ratio of the integrated density between the results image and the IGF-1R background image. 15 cells were analyzed per experimental condition across three-to-four biological replicates.

### Receptor internalization assay in PANC1 cells

PANC1 cells were plated at 2e5 cells per mL density on autoclaved glass coverslips that had been placed in 35 mm plates. Cells were maintained at 37°C with 5% CO_2_ for 24 hours. The cells were washed with 1 mL room temperature PBS and serum starved with DMEM for 24 hours. After serum-starvation, the cells were washed once with 1 mL cold DMEM assay media containing 0.1% BSA, then incubated in 1 mL DMEM assay media at 4°C for 15 minutes for blocking. A humidity chamber was created using a plastic freezer box and placing a distilled water-saturated Chemwipe tissue inside the box. Strips of Parafilm were placed on top. IGF-1R primary Alexa-Fluor 488 antibody (1:50 dilution; IGF-1 Receptor α/IGF1R Antibody (1H7), Santa Cruz Biotechnology, sc-461) and BODIPY TR C5 ceramide complexed to BSA Golgi stain (3 µM; ThermoFisher, D7540) were mixed in DMEM assay media and placed onto the Parafilm sheet at a 50 µL volume. Each coverslip was placed onto the antibody mixture cell side down. The box was covered and the cells were incubated at 4°C for 1 hour for antibody labeling of the endogenously expressing IGF-1R.

Protocol A (Fig S2A) was performed for TIP (MilliporeSigma) and IGF-1R/InsR inhibitor BMS-754807 (Selleckchem, S1124) conditions after IGF-1R antibody labeling. Coverslips were washed with DMEM and transferred into new 35 mm plates containing 1 mL of room temperature DMEM. Coverslips were placed in a 37°C humidity incubator for 15 minutes to allow Golgi staining. Then, coverslips were pretreated with TIP (100 µM) or BMS-754807 (1 µM) in DMEM, respectively. After pretreatment, the 0 minute timepoint (T0) coverslips were washed three times with PBS and fixed with 4% PFA for 10 minutes. The 15 minute (T15) and 30 minute (T30) timepoint cells were stimulated with IGF-1 (50 nM) +/- TIP (100 µM), IGF-1 +/- BMS-754807 (1 µM), or IGF-1 and BMS-754807 +/- TIP in DMEM. Coverslips were incubated at 37°C until the end of each timepoint Afterwards, T15 and T30 coverslips were washed with PBS and fixed as described for T0.

For cell penetrating peptide conditions (commercially synthesized from GenScript; Fig S2C for sequences), Protocol B was applied after the IGF-1R antibody labeling step. A second humidity chamber was created as described above. 150 µL of DMEM was placed on the Parafilm sheet of the second humidity chamber for each coverslip. Each coverslip was placed cell side down onto the DMEM droplets and incubated at 37°C for 15 minutes. A third humidity chamber was prepared. Then, for pretreatment of the cell penetrating peptides, coverslips were placed on 150 µL droplets of DMEM containing either the cTAT-IGF-1R C-tail peptide (100 µL) or c-TAT-KKETAV peptide (100 µL) in the third humidity chamber and incubated for another 15 minutes at 37°C. T0 coverslips were removed and washed with PBS three times, followed by 4% PFA fixation for 10 minutes. The remaining coverslips were stimulated with IGF-1 (50 nM) and treated with cTAT-IGF-1R C-tail peptide (50 µM) or c-TAT-KKETAV peptide (50 µM) in DMEM. 150 µL volume of these treatments were placed on Parafilm sheets in a humidity chamber and each coverslip was flipped over onto the droplets. Coverslips were incubated at 37°C for 15 and 30 minutes. After each timepoint, coverslips were washed with PBS and fixed with 4% PFA as described for T0 cells.

After 4% PFA fixation, all coverslips were washed with PBS and Milli-Q water three times, then airdried for 15-30 minutes with the cell side facing up. Prolong Anti-Fade Mountant (ThermoFisher) was used to mount the coverslips onto glass slides and stored overnight. The next day, valap (vaseline/lanolin/paraffin) was used to seal the coverslips. Cells were imaged on a Nikon Eclipse Ti inverted epifluorescence microscope using a 100x oil immersion objective with 1.4 NA and an Evolve EMCCD camera (Photometrics) or a PCO.edge sCMOS camera in the Nikon Elements software. Z-plane images at 0.6 µm distance were taken for each field of view. Images were processed and analyzed in Fiji using maximum intensity Z-projection. Data analysis was performed by quantifying the fraction of cells with Golgi-localized IGF-1R internalization (Type C cells). This was calculated by dividing the number of cells with Golgi-localized IGF-1R internalization (Type C cells) over the sum of cells with no IGF-1R internalization (Type A), cells with IGF-1R internalization (Type B cells), and cells with Golgi-localized IGF-1R internalization (Type C cells) (Fig S2D). At least 18 cells were analyzed per experimental condition across three-to-four biological repeats.

### Phospho-ERK1/2 (pERK) signaling assay

Protocol was performed as previously described (Patel et al., 2024). Briefly, HEK293 cells were plated in a 35 mm dish at 1.5e6 cell density and maintained at 37°C with 5% CO_2_ for 24 hours. The next day, cells were serum starved with DMEM and transfected with 1 µg IGF-1R pcDNA and 4 µL PEI. 24 hours post-serum starvation and transfection, cells were harvested with DMEM and transferred to a microcentrifuge tube. Cells were centrifuged at 300 g for 5 minutes. Supernatant was discarded and cells were gently washed with DMEM. Cells were then added to an opaque 384-well flat bottom plate (Greiner Bio-One) at 1e4 cells density per well. pERK levels were measured using an HTRF pERK assay kit (Revvity) based on the instruction manual. IGF-1 (50 nM) or IGF-1 with TIP (10 µM) were added to each well. Lysis buffer provided by the assay kit was added to the wells to stop the reaction at the desired timepoints. After all timepoints were completed, the 384-well plate was incubated at room temperature for 30 minutes, shaking at 500 RPM. A premixed antibody solution was added into each well. The plate was covered and incubated at room temperature for 30 minutes, shaking at 500 RPM, then stored overnight. The following day, samples were excited at 314 nm on an HTRF-compatible plate reader (Molecular Devices). Emission values for 665 nm and 620 nm were retrieved. The ratio between 665 nm and 620 nm emission values were calculated to determine pERK levels from each well. Four-to-five technical replicates were collected for each condition, and three biological repeats were assessed.

### PDAC-associated integral membrane protein list

The Subcellular Protein Location and the Cancer Protein Expression (CPTAC MS) databases were retrieved from the Human Protein Atlas database on 5/20/25. From the Subcellular Protein Location database, the Ensemble IDs, gene names, main subcellular protein locations, and additional protein locations were sorted. From the Cancer Protein Expression (CPTAC MS) database, the Ensembl IDs, gene names, and PDAC-associated proteins were retrieved. Python was used to sort through all entries to create a combined library of genes reported for both the subcellular location and PDAC-associated lists. Ensembl IDs were then used to retrieve the corresponding protein sequences from Uniprot using Ensembl as the source database and UniProtKB as the target database. The last three amino acid sequences of each protein were identified as either PDZ-binding motif (PBM) Class I (S/T-X-Φ), II (X-X-Φ), III (X-X-C), or unclassified. PBM-containing proteins were further categorized based on their general function. The final list of PDAC-associated integral membrane protein for display contains the gene name, Uniprot entry name, last three amino acid sequence, PDZ classification, and main protein type (Table S1).

### Statistical analysis

GraphPad Prism 10 was used to create all graphs and perform statistical analysis. All data are represented as mean +/- standard deviation. Statistical tests, number of biological replicates, technical replicates, and number of cells analyzed are reported in the figure legends. P-values are indicated in the figure panels.

## Supplemental material

Fig S1A shows Protocol A timeline for the IGF-1R internalization assay treated with IGF-1 +/- TIP in HEK293 cells. Fig S1B shows Protocol B timeline for IGF-1 stimulated IGF-1R internalization assay for the IGF-1R FFF kinase and AAA C-tail mutants and coexpressing GIPC-IGF-1R (WT and AAA C-tail mutant) in HEK293 cells. Protocol B was also used for GIPC-IGF-1R (WT and AAA C-tail mutant) colocalization assay in HEK293 cells. Fig S1C shows results for IGF-1 stimulated pERK signaling assay in untransfected HEK293 cells +/- TIP treatment. Fig S2A shows Protocol A timeline for the IGF-1R internalization assay with IGF-1, TIP, and BMS-754807 treated PANC1 cells. Fig S2B shows Protocol B timeline for the IGF-1R internalization assay in PANC1 cells treated with cell penetrating peptides. Fig S2C shows table with the complete sequences for the cell penetrating peptides used in the IGF-1R internalization assay in PANC1 cells. Fig S2D shows the quantification metric for Golgi-localized IGF-1R internalization in PANC1 cells. Fig S2E shows a chart and total counts of all the PDAC-associated integral membrane proteins retrieved and sorted from the Human Protein Atlas database that either contain a PBM or are unclassified. Table S1 shows all PDAC-associated integral membrane proteins that contain a Class I, II, or III PBM in their last three amino acid sequence. Gene name, Uniprot entry name, last three amino acid sequence, PBM class, and main protein type are displayed.

## Acknowledgements

We thank Fredrik Sadler for helpful discussions. This research was funded by the NIH (R35-GM126940 to S.S.) and NSF GRFP (#2237827 to D.V.).

## Author contributions

D.V. and S.S. designed the study and wrote the manuscript. N.M.P. performed the endogenous IGF-1R pERK assay in HEK293 cells and data analysis for Fig S1C. D.V. performed all other experiments and analyzed the data. S.S., N.M.P., and I.S.D. assisted with data analysis. E.J.S.R. designed the Python codes to analyze PDAC-associated integral membrane proteins retrieved from the Human Atlas database and assisted with generating the graph for Fig 5A. M.R. cloned the pcDNA for IGF-1R and IGF-1R mutants.

---

**Supplementary Figure 1.**
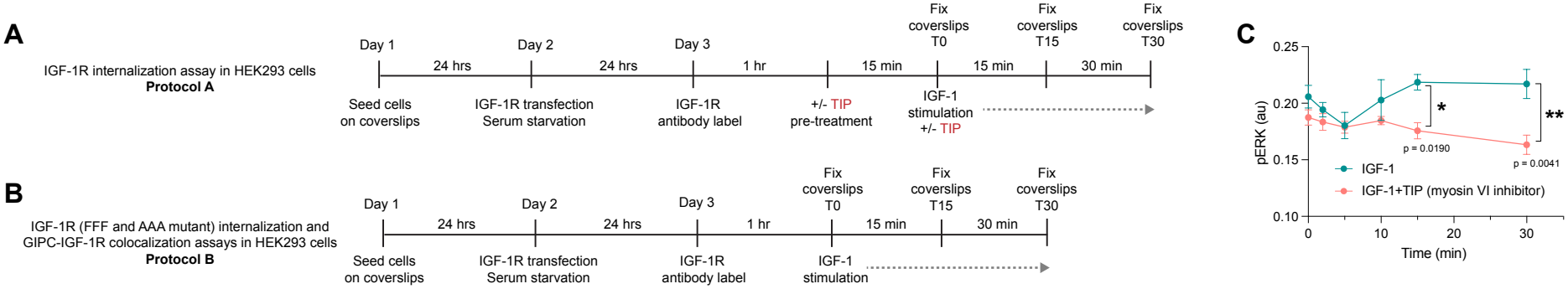
**(A)** Protocol A for the IGF-1R internalization assay in HEK293 cells. Cells were treated with IGF-1 (50 nM) and TIP (100 µM). **(B)** Protocol B for the IGF-1 stimulated IGF-1R internalization assay in HEK293 cells for IGF-1R FFF kinase mutant, IGF-1R AAA C-tail mutant, and co-expressing GIPC-IGF-1R (WT and AAA C-tail mutant) as well as the GIPC-IGF-1R (WT and AAA C-tail mutant) colocalization assay. **(C)** pERK assay in untransfected HEK293 cells stimulated with IGF-1 (50 nM) and without TIP treatment (10 µM). Data represent mean +/- SD of three biological replicates with four-to-five technical repeats per experiment. P-value assessed by paired two-tailed Student’s *t* test.

**Supplementary Figure 2.**
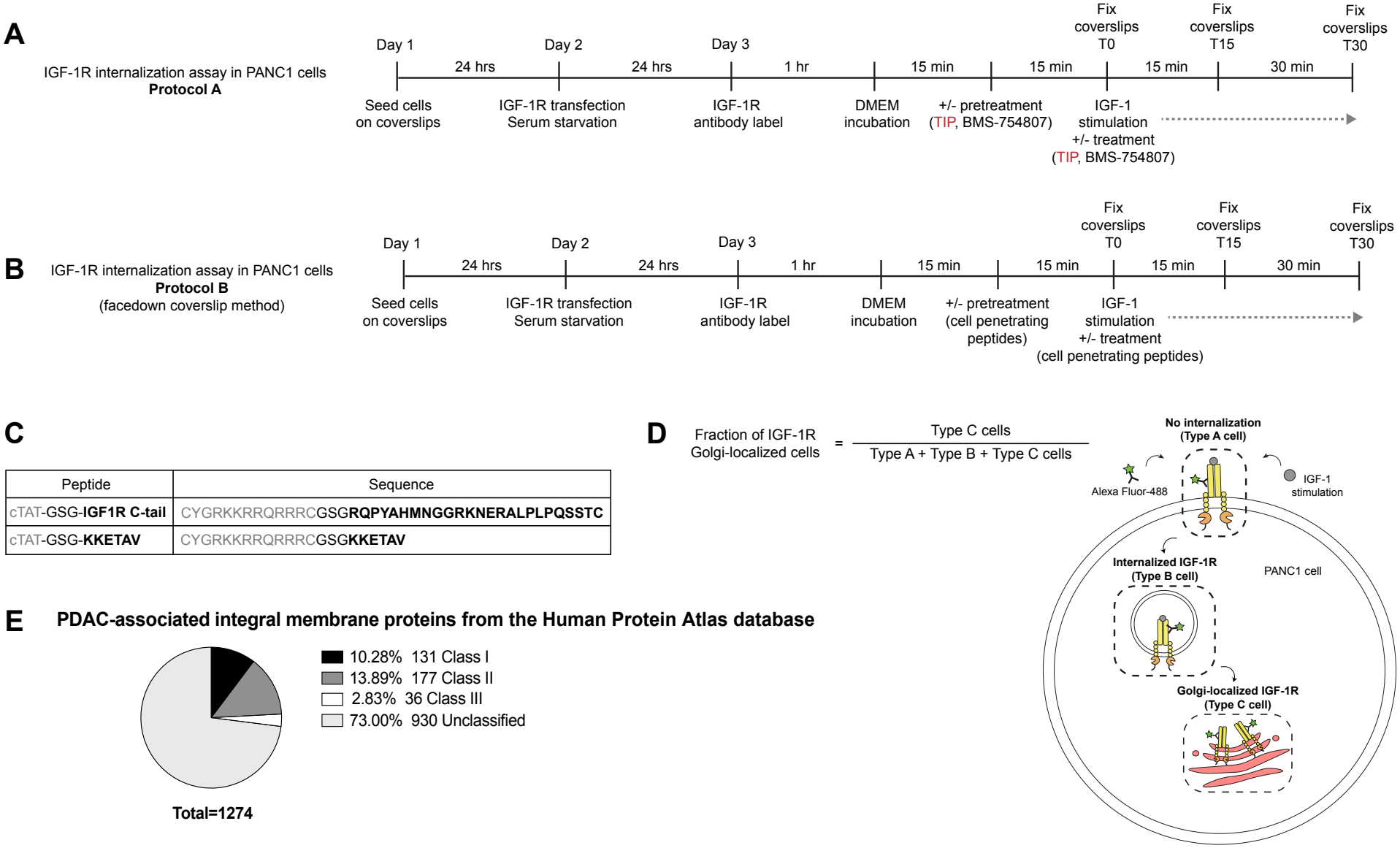
**(A)** Protocol A for the IGF-1R internalization assay in PANC1 cells for IGF-1 (50 nM), TIP (100 µM), and BMS-754807 (1 µM) treated conditions. **(B)** Protocol B for the IGF-1R internalization assay in PANC1 cells treated with cell permeable peptides (50 µM). **(C)** Table displaying the sequences for the commercially synthesized cell penetrating peptides (GenScript) used in the IGF-1R internalization assay in PANC1 cells. cTAT contains the cell penetrating sequence, followed by a GSG linker, and the IGF-1R C-tail or the KKETAV (PDZ domain hexapeptide) sequences. **(D)** Quantification metric for Golgi-localized IGF-1R internalization in PANC1 cells. **(E)** PDAC-associated integral membrane proteins retrieved from the Human Protein Atlas database. Chart displays the total counts and percentages of proteins that have been identified. These proteins either contain a PBM Class I, II, III, or an unclassified motif.

## Notes

### Competing Interest Statement

The authors have declared no competing interest.

